# X-ray microscopy reveals novel aspects of left-right asymmetric morphogenesis in the *Xenopus* foregut

**DOI:** 10.64898/2026.12.11.773001

**Authors:** C. M. Huffstetler, B. Roess, J. Ferguson, S. Jayachandran, M. Womble, N. M. Nascone-Yoder

## Abstract

*Xenopus* frog embryos offer numerous experimental advantages for studying morphogenesis. Unfortunately, their yolk-laden cells render them visually opaque, complicating direct imaging of internal tissue architecture in the intact organism. Although micro-computed tomography (CT) has been used to capture internal structure in other species, standard micro-CT methods are inadequate to resolve microanatomical details in the low-contrast, yolky tissue of the frog embryo. Here, we describe a rapid and straightforward method for visualizing three-dimensional (3D) microanatomy in whole *Xenopus* embryos using X-ray microscopy (XRM). We show that XRM can resolve embryonic tissue architecture at a resolution comparable to standard histology and, when combined with radio-opaque lineage tracers, can be used to track the 3D contributions of specific cell populations in intact embryos. We employed this modality to visualize the emergence of left-right asymmetric organs in a region of the *Xenopus* foregut that gives rise to high anatomical complexity. Whole embryo XRM scans revealed previously unknown features of asymmetric morphogenesis and provided novel insight into the etiology of laterality-related birth defects. XRM imaging offers new possibilities for resolving *Xenopus* development at multiple scales.

## Introduction

Embryos of the frog, *Xenopus laevis*, offer numerous practical advantages for developmental biology (Blum and Ott 2018; Duncan and Khokha 2016). They are large, highly manipulable, and amenable to diverse experiments including explant culture, pharmacological inhibition, and tissue-targeted gene misexpression (Moody and Kline 1990; Danilchik 2011; Kostiuk and Khokha 2021). Such manipulations are feasible because frog embryos develop *in vitro*, fueled by intracellular yolk platelets. However, their ubiquitous yolk also scatters light, rendering the embryo visually opaque for much of development (Chu and Davidson 2022; Nguyen et al. 2019). Consequently, imaging internal microstructure in *Xenopus* requires laborious reconstruction of serial histological sections or extensive tissue clearing and staining steps that offer limited penetration depth and can compromise tissue integrity (Nguyen et al. 2019; Wallingford 2010).

For other model embryos, micro-computed tomography (micro-CT) has become a powerful tool for non-destructive visualization of internal anatomy (e.g., Handschuh and Glösmann 2022; Hsu et al. 2019; Wise et al. 2013; Lin et al. 2018; Metscher 2009b). Micro-CT is generally performed by staining the soft tissues with high-Z contrast agents (e.g., lead, iodine, phosphotungstic acid, or osmium tetroxide) and using a rotating stage to capture two-dimensional X-ray projections of the sample at all angles. Hundreds to thousands of projections acquired after a full revolution of the sample are then computationally reconstructed into a complete 3D volume that can be visualized through any section plane and segmented to render 3D models of internal organs. The micron-scale resolution (5−100*μ*m) of micro-CT has enabled qualitative and quantitative phenotyping and facilitated large-scale phenomics (Dickinson et al. 2016; Wong et al. 2014, 2013).

In *Xenopus,* micro-CT has been used to document post-embryonic development and metamorphosis (Ishii et al. 2023; Laznovsky et al. 2024; Schmidt 2011). Prior to these late stages, however, frog embryos are not well suited for this modality, as their yolk content reduces tissue contrast, and the size of the X-ray focal spot limits resolution at high magnification (Rueckel et al. 2014; Zekavat et al. 2024; Metscher 2009a). In contrast, nano-computed tomography (nano-CT) systems, which use synchrotron beamlines to generate brighter and more concentrated X-rays, can achieve impressive sub-micron resolution of whole *Xenopus* embryos (<500nm down to tens of nm; Moosmann 2014, 2013). However, there are only a few dozen synchrotron facilities in the world, and these have limited accessibility, making nano-CT infeasible for routine phenotyping.

X-ray microscopy (XRM) systems bridge the gap between micro- and nano-CT. Like other CT methods, XRM captures 2D X-ray projections and computationally reconstructs them into a 3D volume. But XRM instruments also incorporate an advanced optical magnification step, achieving higher resolution of low contrast samples than micro-CT without a synchrotron (around ∼1 *μ*m, down to ∼ 500 nm; Withers et al. 2021; Walton et al. 2015). As this methodology is commonly used to visualize non-biological specimens (e.g., in materials science, geology, archaeology), XRM systems are widely available in university core facilities. XRM has been used with biological samples, such as liver biopsies and whole seeds (Bidola 2017; Krenkel 2016), but whether XRM can enable histological-level phenotyping in a yolky embryo has not been explored.

Here, we describe a non-destructive XRM-based method for visualizing internal microanatomy in whole *Xenopus* embryos. We found that XRM reconstructions can provide tissue-level details comparable to standard histology in a fully manipulable 3D context. We applied XRM to examine the morphogenesis of left-right (LR) asymmetric anatomy in a region of the yolky foregut that generates multiple organs in close proximity. XRM imaging accurately captured the histological-level asymmetries that shape each organ, distinguished abnormal LR phenotypes, and even revealed previously unrecognized tissue-level lateralities. Finally, we demonstrated that a radiopaque contrast dye can be microinjected into individual *Xenopus* blastomeres for XRM-resolved lineage tracing. This method opens new avenues for relating tissue architecture to 3D morphology in the *Xenopus* model.

## Results and Discussion

### XRM reveals *Xenopus* internal development at high resolution

To determine the utility of XRM for distinguishing microanatomical details in whole *Xenopus* embryos, samples were fixed and stained to highlight soft tissues and cell nuclei, before being immobilized in custom chambers for XRM scanning (Fig S1; see Materials and Methods for detailed preparation and imaging parameters). Optical sections of 3D XRM volumes revealed the internal microarchitecture of the embryo at high resolution (Fig 1). For example, XRM resolved notochord vacuolization (No; Fig 1B), the striated fibrils of skeletal muscle (So; Fig 1B-D), and the shapes and sizes of individual endoderm cells (Mg; Figs 1E-F). Sections through the yolky gut tube, in particular, are comparable to hematoxylin and eosin-stained histological sections, as eosin labels intracellular yolk platelets, often obscuring cell membranes (cf. Fig 1G to Fig 1H). Triplanar views (Fig 1I) and fly-through animations (Movie 1) reveal relative 3D relationships of nascent organs.

**Figure 1:**
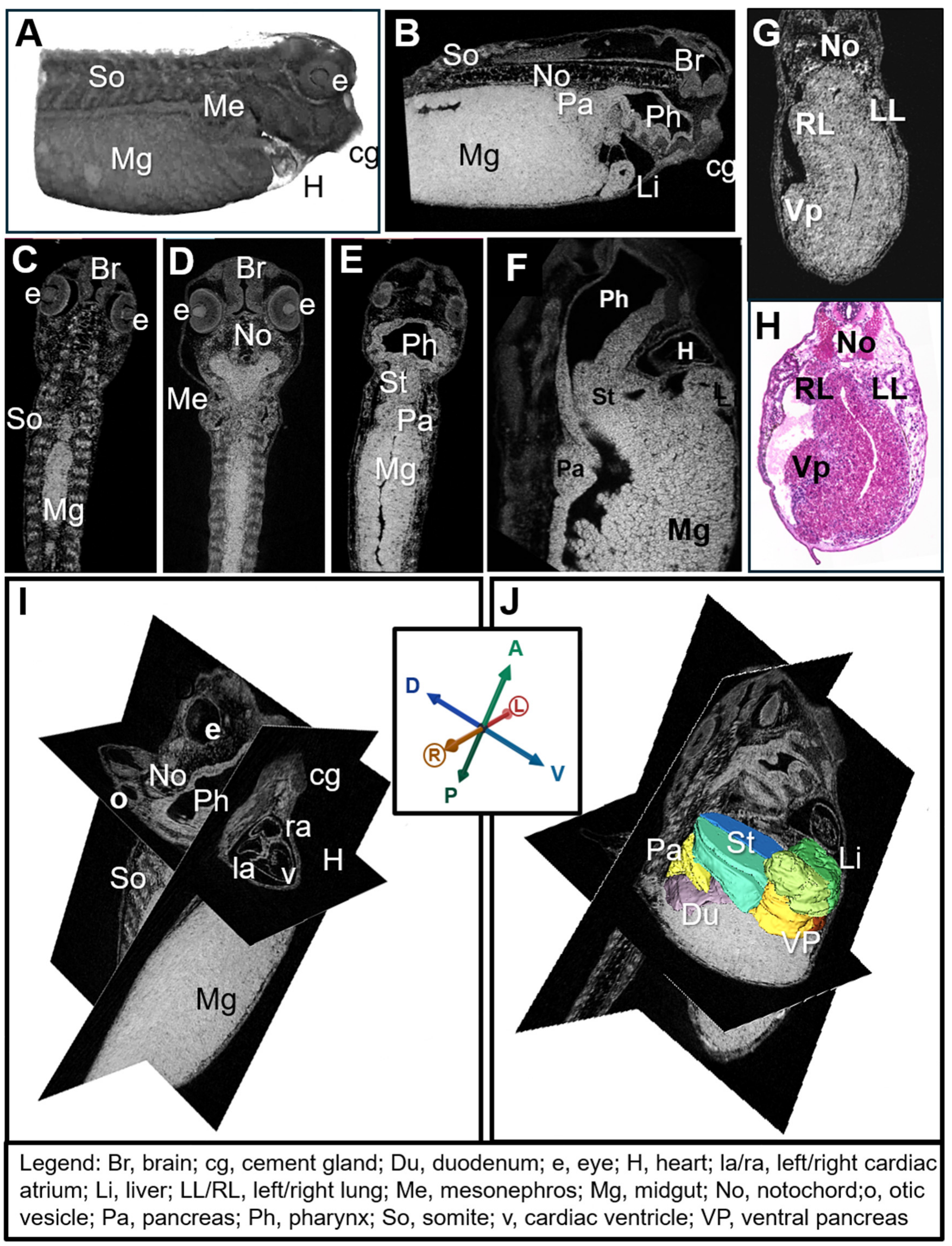
XRM imaging provides histological resolution of *Xenopus* internal anatomy. Volume ray casting of whole embryo (NF37; Dragonfly3D), viewed from the right (A). Sagittal (B, F) and frontal (C-E) sections of embryo in A. Transverse section of the foregut (NF39; G) with a comparable hematoxylin and eosin-stained tissue section (NF40; H). I-J) Triplanar views of embryo in A, with (J) and without (I) organ segmentation (3D Slicer).

### XRM reveals left-right asymmetric morphogenesis of multiple organs in the *Xenopus* foregut

Multiple organs derived from the vertebrate gut tube acquire left-right (LR) asymmetric morphologies and/or positions during development. The foregut, in particular, gives rise to several asymmetric organs in close proximity, generating 3D anatomical complexity as they each undergo distinct asymmetric morphogenesis. For example, the stomach forms a leftward curvature, the duodenum rotates into a C-shaped loop, the liver generates distinct left and right lobes, and both the liver and pancreas must rotate clockwise/rightward around the foregut to reach their final anatomical positions (Sadler 2023; Larsen 2001).

*Xenopus* is an ideal model for investigating mechanisms that give rise to this convoluted anatomy. The embryonic organs are relatively large and, in only a few days, acquire 3D anatomical complexities akin to higher vertebrates. Indeed, the cellular mechanisms underlying the asymmetric morphogenesis of the stomach and liver were originally identified in *Xenopus* studies that focused on single organs and analyzed individual tissue sections (Womble et al. 2018; Davis et al. 2017). In the present study, we used XRM to simultaneously visualize asymmetric morphogenesis in multiple foregut organs in 3D (Fig 1J).

### XRM captures LR asymmetric stomach/duodenum morphogenesis

We first confirmed that XRM can capture known events in asymmetric foregut morphogenesis. For example, the left and right walls of the prospective stomach are initially symmetric (Fig 2A). Cells on the left side undergo rearrangements that expand the left wall in both anteroposterior and dorsoventral directions, creating a convexity that will become the greater curvature (blue dotted lines, Fig 2B-C; Davis et al. 2017).

**Figure 2.**
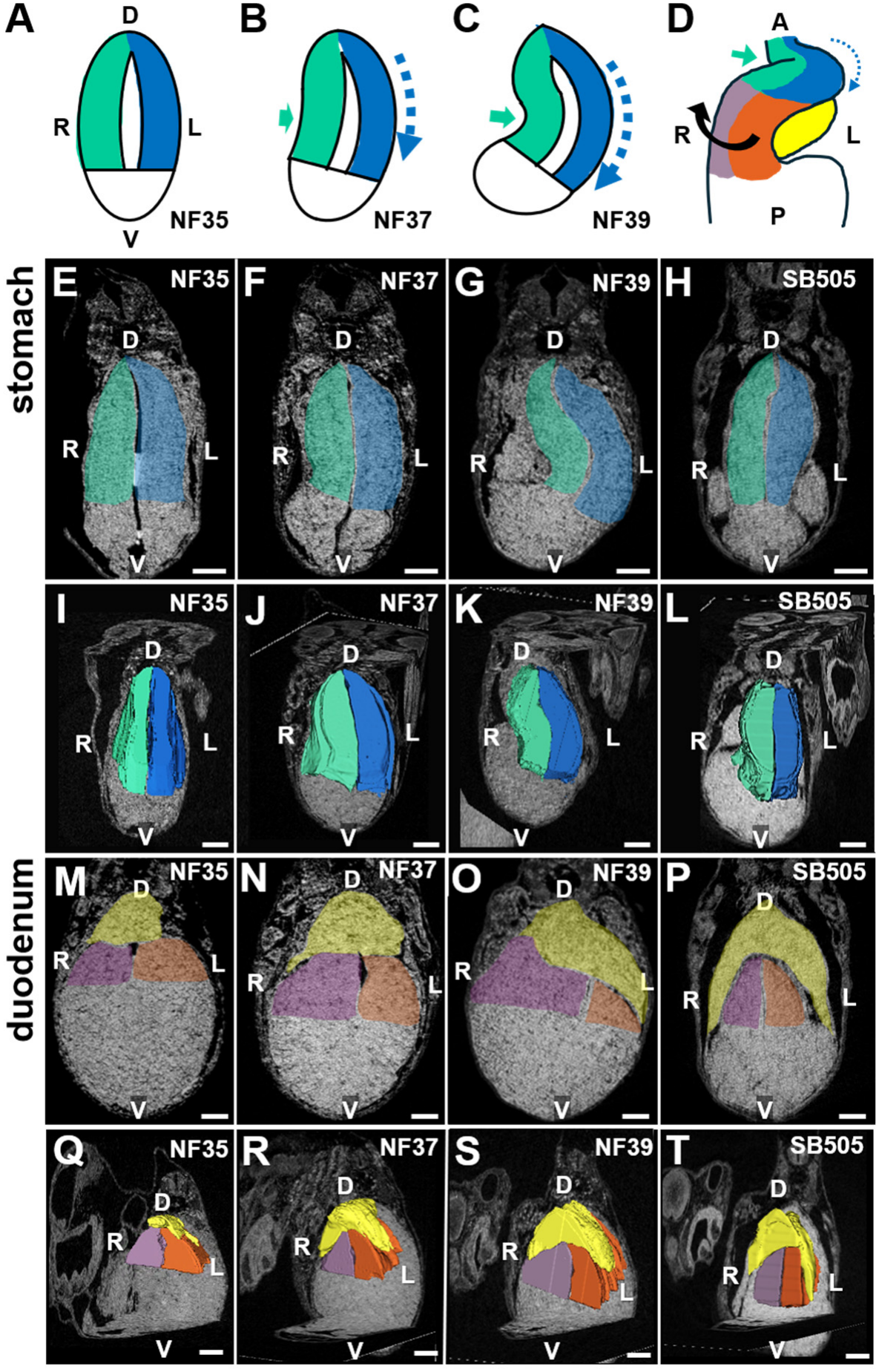
XRM captures LR asymmetric stomach and duodenum morphogenesis in normal and abnormal embryos. A-C) Diagram of transverse sections through stomach at successive stages of curvature (anterior views). From NF35 (A), NF37 (B) to NF39 (C), the left stomach wall (blue) undergoes cell rearrangements that expand the wall outward (blue curved, dotted arrow), while the right wall (teal) wall bends inward (teal arrow). D) The curved stomach and clockwise-rotated duodenum (black arrow) as they appear at later stages (NF41, ventral view). E-H) Transversely-oriented optical sections at NF35 (E), NF37 (F) and NF39 (G) show developing stomach asymmetry (anterior views). The stomach of SB505124-exposed embryo (NF39) remains midline (H). I-L) Volume reconstructions of the normal stomach at NF35 (I), NF37 (J) and NF39 (K), and SB505124-exposed stomach (NF39; L), in triplanar (anterior) view. M-P) Sections posterior to the stomach reveal that the left (orange) and right (purple) walls of the duodenum acquire different widths from NF35 (M), NF37 (N) to NF39 (O), shifting the lumen leftward under the dorsal pancreas (yellow; anterior views). The duodenum of SB505124-exposed embryo (NF39) remains centralized (P). Note that only the dorsal duodenum was segmented, as it was not obvious where to divide the ventral portion into left vs right. Q-T) Volume reconstructions of the dorsal pancreas and duodenal walls at NF35 (Q), NF37 (R) to NF39 (S), and in an SB505124-exposed embryo (NF39; T), shown in anterior-left triplanar views.

Simultaneously, the right side forms a concavity that compresses its anteroposterior and dorsoventral dimensions to become the lesser curvature (teal arrows, Fig 2B-C). The distinct sizes and shapes of the contralateral stomach walls result in organ-scale asymmetry (Fig 2D; Davis et al. 2017).

This symmetry-breaking process is easily discernible with XRM models. In transverse optical sections of an embryo prior to stomach curvature (NF35; Fig 2E; Movie 2), the walls of the prospective stomach appear symmetrical, but by NF37, the left wall has begun to expand outward, while the right wall appears flattened or slightly concave (Fig 2F). At NF39 (Fig 2G), the left stomach wall is obviously convex and extends farther ventrally than the right wall, while the right wall has formed a concavity. Stomach-specific segmentation and volume rendering reveals these changing contours in 3D (Fig 2I-K).

In addition to capturing stomach curvature, the whole-embryo context provided by XRM also yielded unexpected insight into the development of LR asymmetry in a neighboring region of the gut tube. In contrast to the stomach, which forms a leftward curvature, the duodenum rotates clockwise to form a C-shaped gastroduodenal loop (Fig 2D; Muller et al. 2003). It is commonly assumed that the looping of the duodenum is a passive response to the curvature of the stomach (Sadler 2023; Larsen 2001; Frazer 1919). However, XRM revealed that, like the stomach, the walls of the early duodenum also become LR asymmetric. For example, the duodenal lumen is initially symmetrical at NF35, but skews leftward by NF39 (Fig 2M-O, Q-S), suggesting that distinct morphogenetic events occur in the left vs right walls of this organ, similar to the asymmetric cell rearrangements that occur in the opposing stomach walls (Davis et al. 2017). The significance of this previously unrecognized asymmetry for duodenal morphogenesis remains to be investigated, but this incidental finding shows that XRM images have sufficient resolution to uncover novel features of internal morphogenesis.

### XRM captures LR asymmetric liver morphogenesis

Several digestive organs arise from an evagination of the ventral foregut known as the hepatic diverticulum (HD; Tremblay and Zaret 2005; Zorn and Wells 2009). The anterior region of the HD becomes the liver and biliary system, while the posterior region gives rise to the gallbladder, common bile duct, and ventral pancreas rudiments (Sadler 2023; Larsen 2001; Zorn 2008; Zorn and Mason 2001). In *Xenopus*, the right half of the liver region undergoes cell-shape changes and rearrangements between NF35-39 that convolute tissue architecture and expand surface area; in contrast, the corresponding left half remains compact (Fig 3A-C; Womble et al. 2018). These early LR differences establish the contrasting sizes and shapes of the mature liver lobes (Fig 3D; Smallwood 1992; Abdel-Misih and Bloomston 2010).

**Figure 3:**
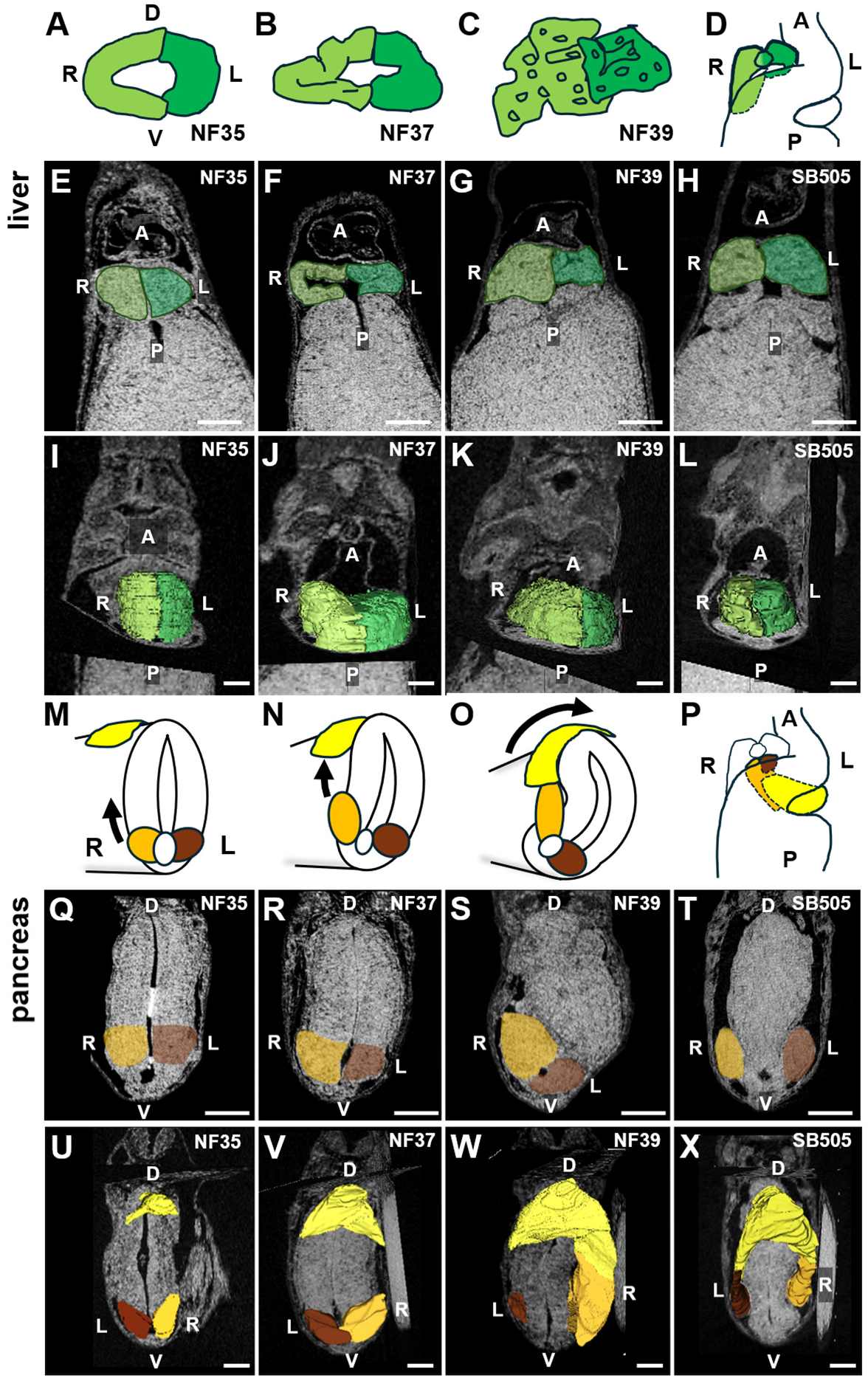
XRM captures LR asymmetric liver and pancreas morphogenesis in normal and abnormal contexts. A-C) Diagrams of transverse sections (anterior view) of the developing *Xenopus* liver, showing that the left (dark green) and right (light green) lobes acquire distinct sizes and tissue organization at NF35 (A), NF37 (B) and NF39 (C). At later stages (NF40-42; D), the asymmetric liver is situated in the dorsal right quadrant of the foregut. E-H) Frontal sections (ventral view) at NF35 (E), NF37 (F) and NF39 (G) show developing asymmetry of the liver; the SB505124-exposed embryo (H; NF39) is abnormal. I-L) Triplanar volume reconstructions of the liver (ventral views) at NF35 (I), NF37 (J), NF39 (K), and in an SB505124-exposed embryo at NF39 (L). M-O) Diagrams of pancreas morphogenesis, show that left (brown) and right (gold) ventral rudiments adopt different sizes and shapes (anterior-right views); the right rudiment (gold) extends dorsally and posteriorly to facilitate fusion with the dorsal pancreas (DP; yellow). At later stages (NF40-42; P), the fused pancreas is situated behind the duodenum. Q-T) Transverse sections (anterior views) of embryos at NF35, NF37, and NF39 show the asymmetry of the ventral pancreas rudiments. The rudiments of SB505124-exposed embryo (NF39) remain symmetrical. U-X) Volume reconstructions of the pancreas rudiments in posterior triplanar view (i.e., opposite the anterior views shown in Q-T) reveal the developing asymmetry and fusion of all 3 rudiments in 3D. Scale bars = 0.1 mM

This morphogenetic process is clearly visible with XRM. In frontal sections at NF35, LR differences in the anterior HD are subtle (Fig 3E, I) but, by NF37, the asymmetric tissue architecture is apparent in both sections (Fig 3F) and 3D reconstructions (Fig 3J). By NF39, complex asymmetries can be visualized in the maturing lobes (Fig 3G,K).

### XRM reveals novel asymmetries in pancreas morphogenesis

In contrast to the liver, the morphogenetic events that shape the LR asymmetry of the pancreas are less well understood. Whereas the anterior HD gives rise to the liver, the posterior HD gives rise to paired ventral pancreas (VP) rudiments (Spence et al. 2009; Zorn 2008; Zorn and Wells 2009) that must fuse with the dorsal pancreas (DP) to comprise the complete organ (Kelly and Melton 2000; Gittes 2009; Pan and Brissova 2014; Pearl et al. 2009). It is thought that this fusion is enabled by the clockwise rotation of the duodenum “carrying” the VP to a more dorsal position, i.e., into physical proximity with the DP (Larsen 2001; Gittes 2009; Pan and Brissova 2014). In some vertebrates, the left VP rudiment degenerates, although in *Xenopus* it is retained to fuse with the mature organ. The final fused pancreas is located dorso-posterior to the stomach (Fig 3P).

In contrast to this model, XRM showed that, in *Xenopus*, the right VP contacts the DP independent of overt gut rotation (Fig 3Q-S). When the paired VP rudiments become evident as bulges in the posterior HD, they are similar in size (NF35; Fig 3Q,U). However, by NF37, the left and right VP start to undergo distinct morphogenetic processes. The left VP remains compact, but the right VP enlarges and elongates dorsally and posteriorly, i.e., towards the DP (Fig 3R,V). By NF39, the right VP is already in contact with the DP, prior to the formation of the gastroduodenal loop (Fig 3W). These observations are unexpected and suggest that the right VP may not depend on gut rotation to fuse with the DP; instead, fusion seems to be initiated by directional growth and elongation of the right VP itself.

### XRM detects heterotaxy phenotypes in the *Xenopus* foregut

To determine if XRM can be used to phenotype anomalous asymmetries, we treated neurula-stage embryos with SB505124, an inhibitor that disrupts signaling via the TGF-beta molecule *nodal,* whose left-side-specific expression is necessary to impart asymmetry to developing organs (Blum et al. 2014; Levin et al. 1995; Lowe et al. 1996; Okada et al. 1999). This exposure induces randomized LR phenotypes analogous to those seen in patients with congenital laterality defects (Dush et al. 2011).

In SB505124-exposed embryos, XRM revealed histopathological-level changes in all three organs (NF39; Movie 3). In contrast to the left convexity and right concavity seen in untreated stomachs, the walls of the SB505124-treated stomach are symmetrical (Fig 2H, L). Consequently, the overall stomach remains straight at stages when it would normally have curved. The lumen of the neighboring duodenum is also centralized, in contrast to the leftward skew seen in untreated embryos (Fig 2P, T). SB505124-exposed embryos also exhibit a midline liver and symmetrical VP rudiments (Fig 3H, L, T, X).

The morphologies of the liver and pancreas themselves are also abnormal in SB505124-exposed embryos. For example, the lobation of the liver exhibits partial reversal, i.e., the left side exhibits a larger and more convoluted tissue architecture akin to that normally seen on the right side (Fig 3H, L). Moreover, rather than developing asymmetrically, both VP rudiments have expanded dorsally and posteriorly, i.e., both appear to be developing as a right VP rudiment (Fig 3T, X). Consequently, both rudiments have grown towards the dorsal pancreas on opposite sides of the gut tube, forming a complete ring (or “annulus”) of pancreas tissue around the stomach/duodenum.

In humans, annular pancreas is extremely rare (∼1 in 20,000 births) but, interestingly, is more often observed in patients with laterality-related birth defects (i.e., heterotaxy; Maier et al. 2007; Plutecki et al. 2024; Alkhayyat et al. 2022; Bassel et al. 2026). Our observations suggest that annular pancreas may be caused by a persistent left VP executing a “right” morphogenetic program.

Overall, the multiscale view of the *Xenopus* foregut provided by XRM revealed previously unappreciated aspects of normal and abnormal LR asymmetric morphogenesis.

### XRM imaging can detect injected lineage tracers

A unique advantage of the *Xenopus* model is the ability to deliver gene-specific reagents, such as exogenous mRNAs or morpholinos, to desired tissues on the left and/or right side of the body by microinjection. In these experiments, reagents are directly injected into blastomere(s) fated to give rise to the tissue of interest, along with fluorescent reporters (e.g., GFP) to confirm correct tissue targeting (Moody and Kline 1990).

To determine whether lineage tracing can be combined with XRM imaging, we co-injected exogenous mRNA encoding GFP along with a radiopaque contrast agent, “VivoVist” (Nanoprobes, Inc.), into the blastomere fated to become the left side of the foregut. VivoVist injections did not significantly affect the survival of injected embryos compared to injecting GFP mRNA alone (see Materials and Methods). To improve the contrast between VivoVist-injected progeny and neighboring tissues, injected embryos were stained only with hematoxylin (not iodine) for XRM imaging. This method resolved VivoVist-labeled cells in the left stomach wall, distributed in expected patterns (Fig 4A-C). Although the hematoxylin-only staining reduced attenuation of neighboring unlabeled tissues, the shapes of the VivoVist-labeled cells are clearly discernible and can be segmented for 3D reconstruction (Fig 4C-D). Thus, contrast dyes can be combined with XRM imaging to track the fate and 3D distributions of microinjected blastomeres in intact embryos.

**Figure 4:**
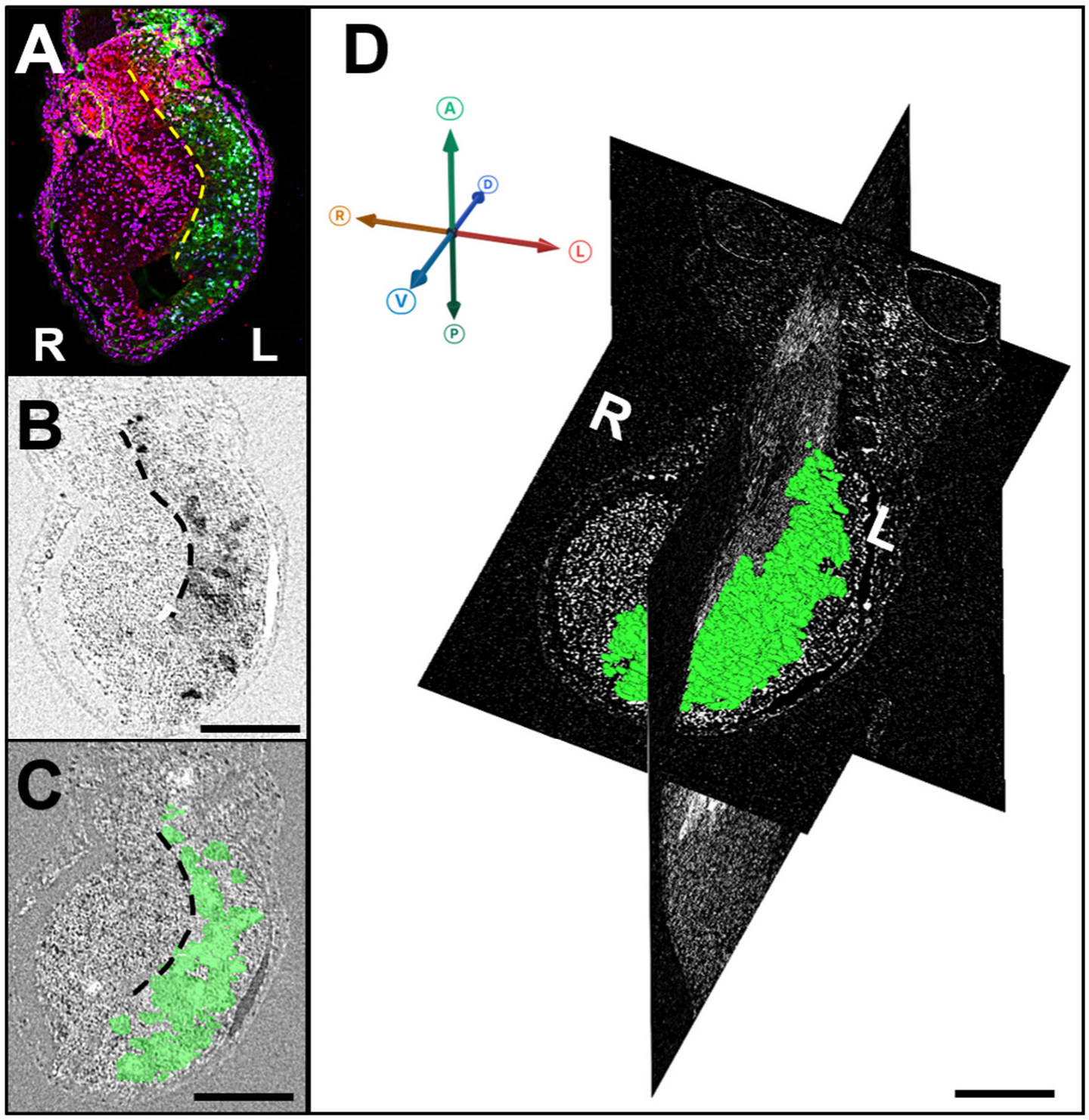
XRM imaging of radio-opaque lineage tracer. A) Transverse histological section through an embryo in which GFP mRNA (green) was targeted to the left stomach wall (NF39); nuclei are magenta. B-C) Transverse optical section through XRM data model of embryo in which VivoVist was targeted to the left stomach wall (NF39). Grayscale was inverted to highlight labeled cells. Select VivoVist labeled cells were segmented (green) to highlight cell shapes in the left stomach wall. D) Volume reconstruction of VivoVist labeled cells in 3D. Scale bars = 0.25 mM

Here we demonstrate that XRM imaging can provide multiscale information about complex morphogenetic events in whole *Xenopus* embryos, achieving a resolution sufficient to distinguish normal and abnormal histomorphology while preserving 3D organ architecture. Preparation for XRM is straightforward, inexpensive, and compared to standard tissue clearing/staining or section reconstruction, relatively rapid (∼72 hrs from fixation to complete 3D volume). Although our XRM data is not equivalent to synchrotron-based histotomography (e.g., Ding 2019), some XRM systems offer advanced features that can further enhance resolution (e.g., phase retrieval; Bidola 2017; Krenkel 2016). Because our XRM pipeline requires long scan times (e.g., ∼20+ hrs) and produces large datasets (∼16 GB), it would not be suitable for high-throughput phenomics. However, once acquired, Z-stacks and videos of normal *Xenopus* stages could be broadly disseminated for research and education as atlases on public repositories. Combined with other well-established experimental advantages of *Xenopus*, XRM imaging offers new possibilities for relating tissue architecture to 3D morphology in this important model organism.

## Methods

### Animals and Embryo Culture

*Xenopus laevis* animals were housed in the North Carolina State University College of Veterinary Medicine vivarium and handled in compliance with Institutional Animal Care and Use Committee (IACUC) regulations. Embryos were obtained by in vitro fertilization, de-jellied using 2% cysteine pH 7.9, and raised in 0.1× Marc’s Modified Ringers (MMR) at 15-23°C. Embryos were staged according to Nieuwkoop and Faber (NF; (Nieuwkoop and Faber 1956; Nieuwkoop et al. 1994; Sive et al. 2000; Zahn 2022).

### Histological Analyses

Cryosectioning and immunohistochemistry were performed as described previously (Grzymkowski et al. 2020). The following primary antibodies were used at specified dilutions and allowed to incubate overnight at 4°C: mouse anti-integrin (clone 8C8, Developmental Studies Hybridoma Bank; 1:100) and rabbit anti-GFP (GFP (Invitrogen, A6455; 1:1000). Slides were washed twice in 1× PBS and incubated for 1 h in blocking buffer containing secondary antibodies: Goat anti-Mouse IgG (H+L), Alexa Fluor 488 (A11029, Thermo Fisher Scientific; 1:1000) and Goat anti-Rabbit IgG (H+L), Alexa Fluor 555 (A21428, Thermo Fisher Scientific; 1:1000). Slides were again washed twice in 1× PBS and incubated for 15 minutes in 1× PBS containing TO-PRO-3 Iodide to stain nuclei (T3605, Thermo Fisher Scientific; 1:1000). Lastly, coverslips were mounted with Prolong Gold (P36930, Thermo Fisher Scientific) and sealed with nail polish. Sealed slides were stored at −80°C until imaging on a Leica TCS SPE confocal microscope. Hematoxylin-Eosin staining was performed by the University of South Florida Pathology Core using routine histological protocols for optical microscopy and slides were imaged using an Olympus VS200 Slide Scanner (brightfield, 20×).

To distinguish the boundaries of the developing stomach, liver, and pancreas for accurate segmentation, RNA *in situ* hybridization was performed on sections of *Xenopus* embryos as described (Butler et al. 2001; Womble et al. 2018). Digoxigenin (DIG)-labeled riboprobes were synthesized from linearized plasmids containing the coding sequences of *X. laevis hhex* (Lipscomb et al. 2006), *barx1* (Square et al. 2015), *ptf1a* (Pearl et al. 2009; Afelik et al. 2006), and *fibrinogen* (Zhao et al. 2012).

### Pharmacological Disruption of Left-Right Asymmetry

Pharmacological dosing with SB505124, a small molecule TGF-β signaling inhibitor (Selleck Chemical, S2186), was conducted as previously described (Davis et al. 2017; Dush et al. 2011; DaCosta Byfield et al. 2004). Briefly, NF18 embryos were raised in 5 µM SB505124 in 0.1× MMR and incubated at 18°C until collection at NF39 (stomach curvature). Media containing an equivalent volume of solvent (DMSO) was used for raising control animals.

### Microinjection of VivoVist Contrast Agent (Fig S1, Step 1b)

VivoVist™ is a high-contrast, micro-CT contrast agent composed of biocompatible, alkaline earth metal nanoparticles and developed by Nanoprobes, Inc. for preclinical small-animal research (Livingston et al. 2025). Low toxicity and low osmolality make it amenable to microinjection. It is a white opaque solution packaged in 75mg vials at 300 mg/mL in phosphate buffered saline, pH 7.4, stored at 4°C Nanoprobes, Inc. (preparation # 1301, Yaphank, New York, USA). Because the solution is opaque, care must be taken to ensure it is thawed and sufficiently mixed. The vial was thoroughly vortexed prior to each injection. The injection mixture was prepared by combining 3uL VivoVist (300 mg/mL) with 1uL GFP mRNA tracer (450 ng/uL). 5nL of this solution was microinjected at the eight-cell stage (1.13 µg VivoVist; 0.56 ng GFP mRNA), targeting a blastomere fated to contribute to the left side of the foregut (see Fig S1, Step 1b), as previously described (Davis et al. 2017; Wyatt et al. 2021). Successful *Xenopus* microinjections were confirmed in live embryos via fluorescence imaging on a Zeiss Lumar stereoscope and using Zeiss Xradia Scout-and-Scan X-ray preview in embryos fixed for XRM.

Survival of VivoVist and GFP mRNA co-injected versus GFP mRNA only injected groups was compared by logistic regression using injection type and clutch as categorical predictors (n=5 clutches; 280 total embryos per injection type), with significance assessed via a likelihood-ratio test and 95% profile-likelihood confidence intervals (GraphPad Prism 11.0.2, GraphPad Software, www.graphpad.com). Injection type did not significantly affect survival (control 86.8% versus treated 87.9%; OR=1.10, 95% CI 0.67-1.83; χ²(1)=0.15, p=0.70).

### Specimen fixation, nuclear staining and contrast (Fig S1, Step 1a)

Whole *Xenopus* embryos were fixed in 4% paraformaldehyde (PFA) in 1× phosphate-buffered saline (PBS) overnight at 4°C. Fixed samples were rinsed three times in 1× PBS and stained with Gill’s Hematoxylin II for 24 h at room temperature in the dark. After three rinses in 1× PBS, samples were incubated in 5% Lugol’s iodine (I_2_/KI) for 24 h at room temperature in the dark to enhance soft-tissue X-ray attenuation contrast. Samples were then rinsed three times in 1× PBS and either processed immediately or stored in 1× PBS in the dark at 4°C for up to 2 weeks. To allow for maximum contrast between injected and uninjected cell progeny, the Lugol’s step was omitted for VivoVist-injected embryos (Fig S1, Step 1b).

### Sample embedding (Fig S1, Steps 2-6)

Custom immobilization chambers were assembled from a trimmed 200uL pipette tip (Genesee Scientific, 26-412) sealed to a PCR tube cap (Fisher Scientific, 14-222-262). A solution of 2% low-melting-point agarose (Promega, V2111) was prepared in 1× MMR and held molten at 37°C. To promote even agarose infiltration and minimize thermal and osmotic shock, samples were taken through a PBS-graded agarose series before transfer to 2% agarose. Each sample was aspirated into a wide-bore glass Pasteur pipette and transferred directly into an immobilization chamber pre-filled from the bottom up with 2% low-melting-point agarose (held at ∼27°C) using a 9” glass Pasteur pipette. Overfilling the chamber with agarose was preferred, as we found this to be the best way to prevent bubbles. Lastly, a blunt-tipped needle was used to position each specimen centrally within the chamber, ensuring that no part of the sample contacted the chamber walls. After the sample had set in the agarose, chambers were topped off with molten agarose, sealed with hot glue or modelling clay, and wrapped in self-sealing waterproof film (Parafilm). Care was taken to seal chambers entirely, as incomplete sealing permits evaporation and specimen movement during scanning, which can blur or ruin the subsequent XRM data. Samples were kept at room temperature to prevent diffusion of contrast agents, and scans began within 2-3 hours of embedding.

### X-ray microscopy data acquisition (Fig S1, Step 7)

Intact embedded specimens were imaged by micro-computed tomography (micro-CT) on a Zeiss Xradia 510 Versa 3D X-ray microscope (Carl Zeiss X-ray Microscopy, Pleasanton, CA, USA), a high-resolution 3D imaging system equipped with a 30–160 kV, 10 W X-ray source, and a dual-stage detector fitted with switchable objectives (0.4×, 4× and 20×). *Xenopus* scans were acquired using the 4× objective. For NF35, NF37-38, NF39, and SB505124 scans, the source was operated at 40 kV and 74.0 µA (∼3 W) without a source filter. For VivoVist scans, the source was operated at 50 kV and ∼3 W; Transmission Value per sample was consulted to select source filter LE2 (Zeiss and Microscopy 2016). The source-to-rotation-axis and detector-to-rotation-axis distances were 15.07 mm and 38.39 mm, respectively, giving a reconstructed isotropic voxel size of ∼1 µm (0.96 µm) and a field-of-view of 1.9 mm. A total of 1,601 projections were collected over 360° at an exposure of 40 seconds per projection with no camera binning. Embryos were scanned at stages before (NF35, Movie 2), during (NF37-38, Movie 1), and after (NF39, Movie 3) stomach curvature, in at least triplicate (NF35 n=5; NF37-38 n=3; NF39 n=3). Scan times were ∼20 hours. Before each acquisition, a 30-minute warm-up scan was performed using the same source parameters to allow for thermal stabilization.

### Tomographic reconstruction (Fig S1, Step 8)

Three-dimensional volumes were reconstructed from the projection series by filtered back-projection using the Feldkamp–Davis–Kress (FDK) cone-beam algorithm implemented in the instrument’s reconstruction software (Scout-and-Scan Control System Reconstructor, Zeiss; Feldkamp et al. 1984), with a beam hardening constant of 0.05, smoothing of 0.5, binning 1, and automatic center-shift correction. Drift during acquisition was corrected using Zeiss Adaptive Motion Compensation (Zeiss and Microscopy 2016). Reconstructed micro-CT volumes were exported as 16-bit grayscale TIFF stacks.

### Segmentation and Analysis (Fig S1, Step 9)

Image processing, segmentation, and visualization were performed in 3D Slicer (version [5.12.4]; www.slicer.org; Fedorov et al. 2012) on a Dell Pro Max Tower T2 workstation (24-core Intel Core Ultra 9 285K CPU, 128 GB RAM and an NVIDIA RTX 4000 Ada Generation GPU, 20 GB).

TIFF stacks were imported into 3D Slicer, and Transform Matrix was used to orient the 3D volume according to 3D Slicer’s default 3D axis labels: Anterior/Posterior (Head/Tail); Superior/Inferior (Dorsal/Ventral); Left/Right. Because the sample could not realistically be perfectly aligned with the scan axes, 3D Slicer’s Rotation Transform was additionally used to perfect the virtual section angle. The 3D volume was first centered on the origin such that rotations pivoted about the sample’s center. It was then manually adjusted in the necessary planes, using symmetry of the eyes, somites, otic vesicles, and kidney tubules as landmarks, until the axial (transverse), sagittal, and frontal slice views were straight and comparable to *in situ* hybridization data used as segmentation markers. Lastly, 3D volumes were cropped and resampled using the Crop Volume module (interpolated cropping; linear interpolation; spacing scale 1.50x) to produce a less computationally costly working volume. Transforms were hardened to preserve changes.

The Segment Editor module was used to segment the entirety of the dorsal pancreas in addition to the right and left sides of the developing stomach, duodenum, liver, and ventral pancreas rudiments. The Threshold tool was used to define a range of segmentable voxels such that sample tissue was included and background was excluded. Paint, Draw, Fill Between Slices, and Wrap Solidify tools were used within the Segmentation Editor module. To confirm early tissue boundaries, virtual sections were compared to images of comparable sections subject to immunohistochemical staining and/or *in situ* hybridization (e.g., Fig S2; Kelly and Melton 2000; Pearl et al. 2009; Rankin et al. 2012; Davis et al. 2017; Womble et al. 2018). Segmentation choices were confirmed in multiple planes and in 3D, using the Show 3D option in the Segment Editor module. 3D representations were captured in orthographic views via the SceneViews module, exported as .obj models and saved as MRML Scenes alongside .seg.nrrd segmentation files.

### Movies

Movie displays of XRM data were created in 3D Slicer using the Screen Capture module and in Dragonfly 3D World (Object Research Systems, Montréal, QC, Canada) using the Movie Maker panel and clipping box. We used 3D Slicer to visualize segmentations in the tri-planar 3D view but found Dragonfly to be more capable of handling direct 3D volume renderings (volume ray casting) on our particular machine, and the “Outlined EC (ortho)” preset provided an excellent view of internal and external structures simultaneously. Videos from both platforms were joined using Adobe Premiere Pro 2026 (Adobe, San Jose, CA, USA).

## Data Availability

Datasets are presented as already reconstructed 8-bit TIFF stacks, available from the Dryad Digital Repository (Huffstetler et al. 2026); dryad.gmsbcc36q. TIFFs can be visualized using any image viewer; however, a dedicated 3D viewer is recommended to appreciate 3D volumes in their entirety. 3D Slicer is a free, open source option (Fedorov et al. 2012; Rolfe et al. 2021).

## Acknowledgements

This work was performed in part at the Analytical Instrumentation Facility (AIF) at North Carolina State University (NCSU), which is supported by the State of North Carolina and the National Science Foundation (award number ECCS-2025064). The AIF is a member of the North Carolina Research Triangle Nanotechnology Network (RTNN), a site in the National Nanotechnology Coordinated Infrastructure (NNCI). We thank Anton Janson and Ruksana Baby for assistance and training with the ZEISS Xradia 510 Versa X-ray microscope (XRM). This work was supported by the National Institutes of Health (R01HD117958), the NCSU Research Innovation and Seed Funding program, the NCSU Genetics and Genomics Academy (GGA) Interdisciplinary Seed Grant program and a GGA Summer Teamwork Mini-Grant.

## Supplemental Figures and Movies

**Figure S1.**
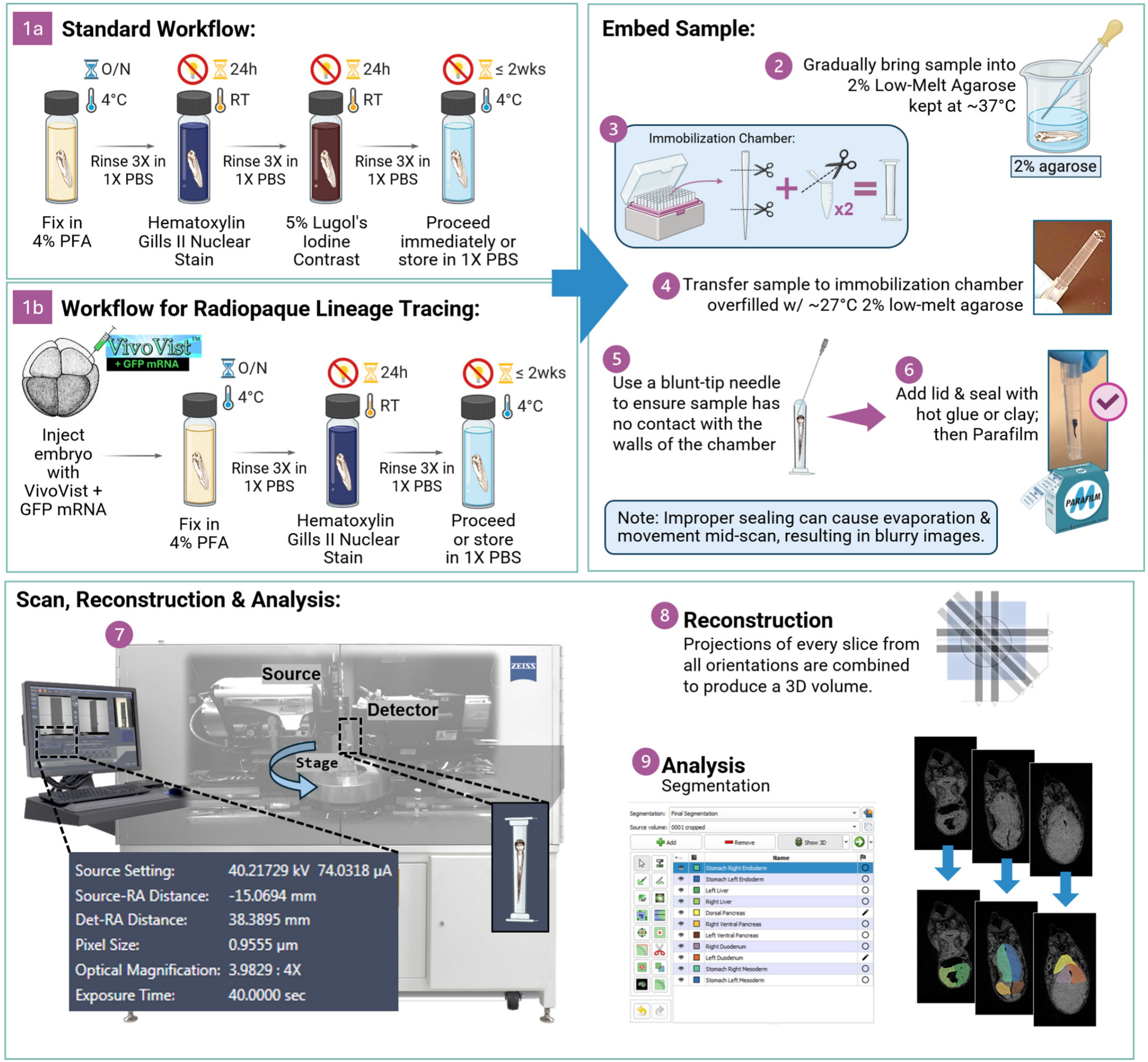
Workflow for XRM imaging and 3D analysis of foregut morphology in *Xenopus* embryos. (Step 1A) Embryos were fixed at the desired NF stage and stained with hematoxylin and 5% Lugol’s Iodine Contrast or (Step 1B) hematoxylin alone for lineage tracing experiments. (Step 2) Stained embryos were suspended in 2% low-melt agarose within a custom immobilization chamber (Steps 3-6) and positioned upright for imaging on a ZEISS Xradia 510 Versa XRM (Step 7; image adapted from Zeiss and Microscopy 2016). (Step 8). Projections were reconstructed into a 3D volume with an isotropic voxel size of ∼0.96 µm (image adapted from Andrew and Sanapala 2020). (Step 9) Left and right sides of foregut organs (stomach, duodenum, liver, and pancreas) were visualized in Dragonfly 3D World and segmented in 3D Slicer for left-right analyses according to section *in situ* hybridization data (see Fig S2). Partially created in BioRender. Huffstetler, C. (2026) https://BioRender.com/did6o4s.

**Fig S2.**
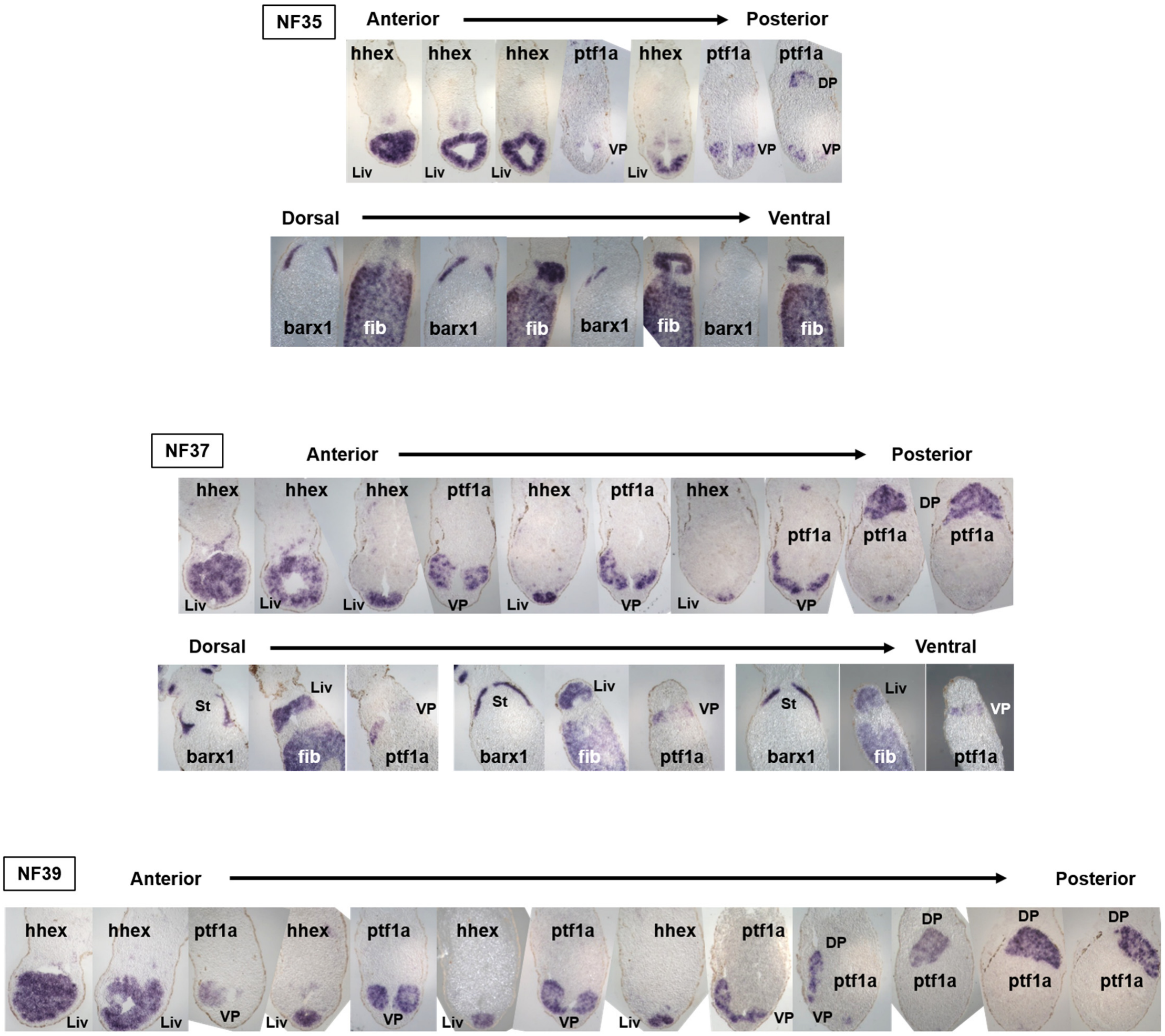
Foregut organ markers used to segment nascent foregut organs. RNA *in situ* hybridization was performed on successive sections of NF35, NF37 and NF39 embryos as described (Womble et al. 2018; Davis et al. 2017), using riboprobes specific for *Xenopus* genes that highlight the boundaries of the developing stomach, liver and pancreas. To mark the liver and gallbladder (Liv), we used *hhex* (liver; Lipscomb et al. 2006) while *ptf1a* (Pearl et al. 2009; Afelik et al. 2006) was used to mark the ventral (VP) and dorsal pancreas (DP) rudiments. A probe for *fibulin* (*fib*; Zhao et al. 2012) demarcated the liver and anterior intestine while *barx1* (Square et al. 2015) indicated the mesoderm layer of the stomach.

**<u>Movie 1. XRM data for a *Xenopus laevis* embryo at NF37</u>**. A 360° view of Dragonfly 3D World volume ray casting was visualized with the “Outlined EC (ortho)” preset. The volume rendering was clipped to reveal internal structures in ventral, anterior, and lateral views. A 360° view of 3D Slicer tri-planar 3D view is followed by an anterior to posterior sweep in transverse section, a dorsal to ventral sweep in frontal section, and a left to right sweep in sagittal section. Voxel size, 0.955µm; Scale bar, 1mm.

**<u>Movie 2. XRM data for a *Xenopus laevis* embryo at NF35</u>.** A 360° view of a NF35 *Xenopus* embryo in the 3D Slicer tri-planar 3D view, followed by an anterior to posterior sweep through the data in transverse section, a dorsal to ventral sweep in frontal section, and a left to right sweep in sagittal section. Voxel size, 0.955µm; Scale bar, 1mm; Dynamic orientation marker (bottom right): Superior/Inferior (S/I; Dorsal/Ventral), Anterior/Posterior (A/P), Left/Right (L/R).

**<u>Movie 3. XRM data for a normal *Xenopus laevis* embryo (NF39) compared to an embryo with abnormal</u> <u>left-right asymmetry (exposed to SB505124)</u>**. A 360° view of a NF35 *Xenopus* embryo in the 3D Slicer tri-planar 3D view, followed by an anterior to posterior sweep through the data in transverse section, a dorsal to ventral sweep in frontal section, and a left to right sweep in sagittal section. Voxel size, 0.955µm; Scale bar, 1mm; Dynamic orientation marker (bottom right): Superior/Inferior (S/I; Dorsal/Ventral), Anterior/Posterior (A/P), Left/Right (L/R).

